# Compartmentalized proteome constraints pinpoint the Crabtree effect in yeast

**DOI:** 10.64898/2026.12.10.771907

**Authors:** Mauricio Alexander de Moura Ferreira, Yunli Eric Hsieh, Philipp Wendering, Zahra Razaghi-Moghadam, Zoran Nikoloski

## Abstract

Compartmentalization of cellular functions into membrane-bound organelles is the defining feature of eukaryotic life. Cellular compartments allow incompatible reactions to proceed concurrently, sequester toxic by-products, and create cellular microenvironments with locally tuned pH, proton gradients, as well as substrate and enzyme concentrations. These benefits require precise targeting and coordinated transport, whose malfunction impairs cellular functions. Protein-constrained, genome-scale metabolic models (pcGEMs) link reaction fluxes, enzyme turnover numbers, and protein abundances, enabling the study of how allocation of protein resources affects different phenotypes and biotechnological applications. However, pcGEMs assume that the available protein resource is not affected by the presence of cellular compartments that can affect protein concentration via differences in compartment volumes. Nevertheless, these models have been used to demonstrate that protein resource allocation can explain the Crabtree effect in yeast, whereas the analogous overflow metabolism in *Escherichia coli* has been shown to arise from the competition for membrane space of glucose transporters and respiratory chain proteins, leaving these constraints unreconciled. Here, we present the protein pool and enzyme compartment allocation tool (POLECAT), a constraint-based approach that compartmentalizes protein allocation in eukaryotic metabolic models. We show that pcGEMs with compartmentalized protein allocation result in substantially different predictions from those of classical pcGEMs. We identify constraints that reconcile the explanation of the Crabtree effect and reveal effects of compartmentalization on model calibration and integration of experimental data. POLECAT therefore provides a generalizable framework for studying how organelle-level resource allocation shapes eukaryotic metabolism.

## Main text

Compartmentalization of cellular functions into membrane-bound organelles is the defining feature of eukaryotic life ^1^. Cellular compartments allow incompatible reactions to proceed concurrently, sequester toxic by-products ^2^, and create cellular microenvironments with locally tuned pH, proton gradients, as well as substrate and enzyme concentrations ^3,4^. These benefits require precise targeting and coordinated transport, whose malfunction impairs cellular functions ^5,6^. Protein-constrained, genome-scale metabolic models (pcGEMs) ^7^ link reaction fluxes, enzyme turnover numbers, and protein abundances, enabling the study of how allocation of protein resources affects different phenotypes and biotechnological applications ^8–10^. However, pcGEMs assume that the available protein resource is not affected by the presence of cellular compartments that can affect protein concentration via differences in compartment volumes ^11–13^. Nevertheless, these models have been used to demonstrate that protein resource allocation can explain the Crabtree effect in yeast, whereas the analogous overflow metabolism in *Escherichia coli* ^14^ has been shown to arise from the competition for membrane space of glucose transporters and respiratory chain proteins ^15^, leaving these constraints unreconciled.

Although the reconstruction of eukaryotic GEMs considers the compartmentalization of each reaction and metabolite in a cellular compartment, current pcGEM formulations disregard compartmentalization for enzymes and their abundances. Here, we present the protein pool and enzyme compartment allocation tool (POLECAT). POLECAT builds upon existing pcGEM formulations to account for compartmentalization of enzyme usage. Application of POLECAT to the ecYeast-GEM model of yeast ^11^ by considering constraints on compartment volume and enzyme allocation resulted in the ecaYeast-GEM model (Figure 1). In our comparative analysis we considered different layers of constraints: (i) the original ecYeast-GEM model, (ii) the ecaYeast-GEM model, which includes only compartment volume ratios (referred to as “uncalibrated”), and (iii) the ecaYeast-GEM with both compartment volume ratios and bounded compartment enzyme pools (referred to as “calibrated”, see Methods).

**Fig. 1.**
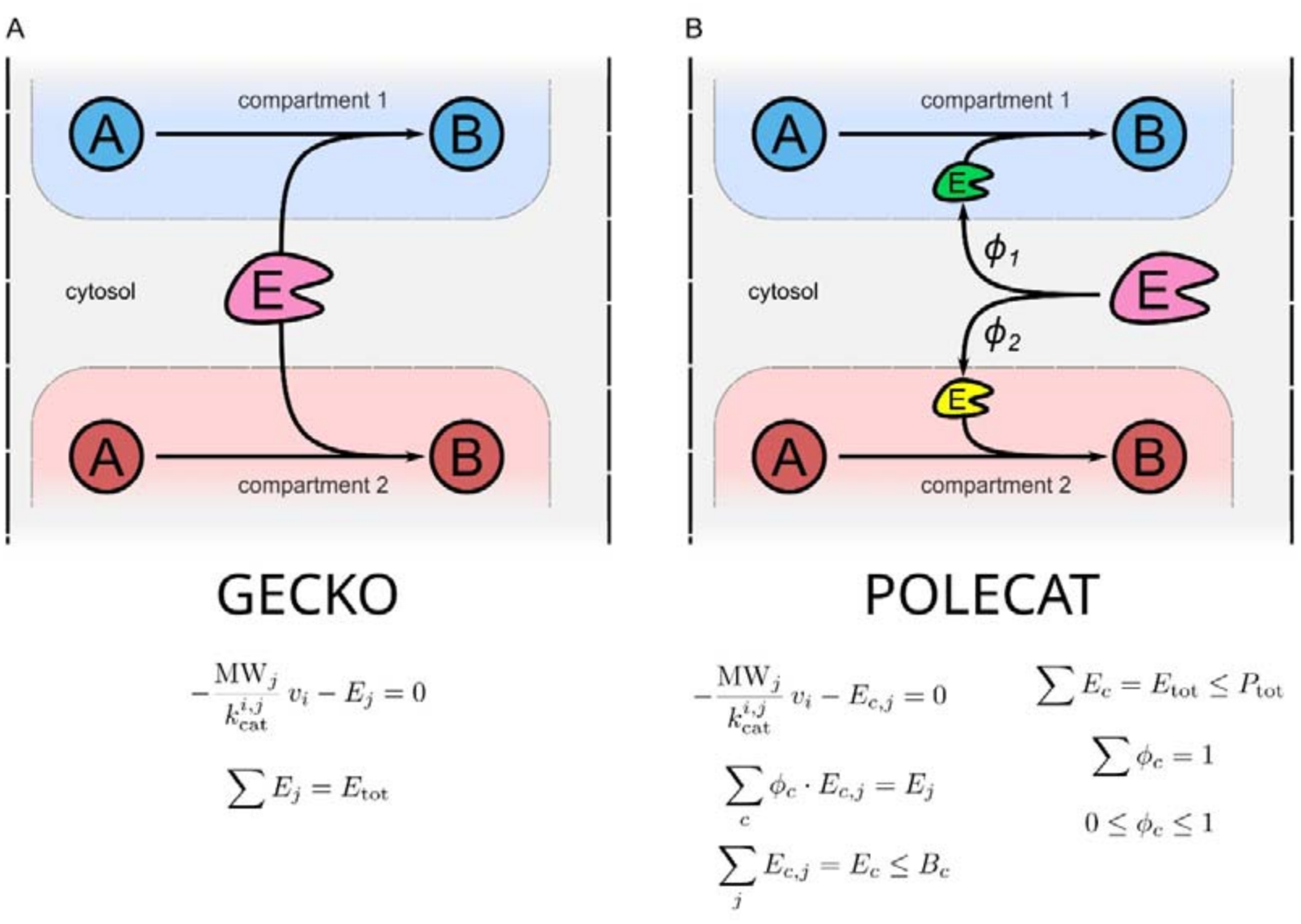
Protein pool and enzyme compartment allocation tool. POLECAT is a restructuring of GECKO-built pcGEMs to account for enzyme usage compartmentalization. **A** GECKO builds upon conventional GEMs, but enzymes are not allocated to the compartments their respective reactions take place. A single enzyme pool is shared for all enzymes, regardless of compartmentalization. Here, MW_*j*_ is the molecular weight of enzyme *j*, 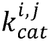 is the turnover number of enzyme *j* that catalyses reaction *i, v*_*i*_ is the flux through reaction *i, E*_*j*_ is the total pool of enzyme *j*, and *E*_*tot*_ is the total enzyme pool. **B** POLECAT assigns a compartment for all enzymes, respecting the compartment where the reaction they catalyse take place. POLECAT considers compartment volume ratios and compartment-specific enzyme pools as constraints. The restructuring and added constraints allow POLECAT models to simulate phenotypes at the resolution of compartments, revealing how compartment-specific resource allocation shapes metabolic phenotypes. Here, *E*_*c,j*_ is the enzyme usage for enzyme *j* in compartment *c, E*_*j*_ is the total pool of enzyme *j* across all compartments, *E*_*c*_ is the total pool of enzymes in compartment *c, B*_*c*_ is the upper bound of the enzyme pool of compartment *c, ϕ*_*c*_ is the volume ratio of compartment *c, E*_*tot*_ is the total enzyme pool allocated to reactions, and *P*_*tot*_ is the total protein in the cell.

pcGEMs often necessitate adjustment of enzyme turnover numbers to match growth predictions ^16^. Using the simple adjustment procedure from classical pcGEMs, we observed that the calibrated version of ecaYeast-GEM requires fewer *k*_*cat*_ adjustments than ecYeast-GEM (Extended Data Fig. 1). To investigate the effects of enzyme compartmentalization, we performed simulations of batch growth and chemostats at increasing dilution rates using different carbon sources. For ecYeast-GEM, we obtained the typical overflow metabolism at higher dilution rates (Figure 2A). The ecaYeast-GEM including only compartment volume ratios was not able to simulate overflow metabolism, i.e., fluxes increased linearly with dilution rates (Figure 2B). However, the inclusion of bounds on the enzyme compartment pools restored the Crabtree effect (Figure 2C), resulting from the calibration of the compartment pool bounds. By inspecting the flux variability, we found that the model including bounds on the enzyme compartment pools exhibited similar flux ranges to the ecYeast-GEM (Figure 2D). Taken together, the chemostat simulations showed that, when bounds on compartment enzyme usage are included, ecaYeast-GEM exhibited no loss of predictive performance in comparison to ecYeast-GEM and is capable of predicting metabolic shifts typical for overflow metabolism.

**Fig. 2.**
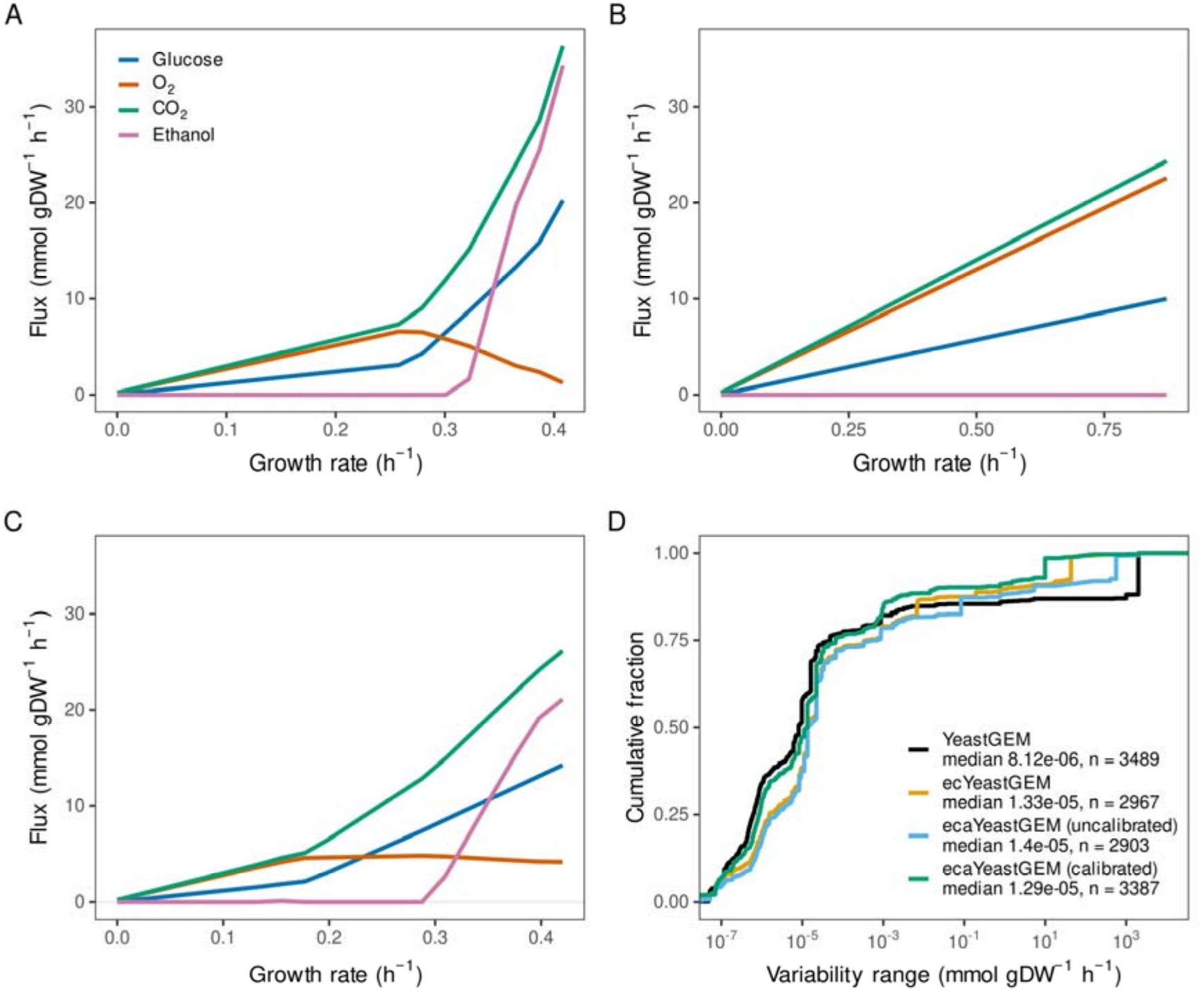
POLECAT models can predict metabolic shifts in agreement with established methods. Fluxes correspond to uptake of glucose and O_2_, and production of CO_2_ and ethanol. **A** ecYeast-GEM. **B** ecaYeast-GEM, no pool bounds. **C** ecaYeast-GEM, including pool bounds. **D** Flux variability for different model variants. The uncalibrated variant is ecaYeast-GEM with no pool bounds. The calibrated variant is ecaYeast-GEM including pool bounds.

To validate these predictions, we tested how each model variant performs in comparison to experimental chemostat data. To this end, we performed two separate optimizations. First, we minimized the total enzyme usage. In the second optimization, we minimized the distance between predicted and measured exchange fluxes. In both simulations, all model variants had the same fluxes and perfectly agreed with the experimental data at dilution rates up to 0.15 h^−1^ (Extended Data Fig. 2). We found that ecaYeast-GEM without compartment bounds was unable to simulate the transition to fermentation, predicting only respiratory activity at all dilution rates. The variant with compartment pool bounds displays the switch to fermentation, albeit earlier than other variants, at dilution rates between 0.2 h^−1^ and 0.3 h^−1^. For ecYeast-GEM, there was an overproduction of ethanol at the higher dilution rates of 0.35 h^−1^ and 0.4 h^−1^, almost double the measured values. By contrast, the ecaYeast-GEM model with or without compartment bounds closely matched the experimental data at these higher growth rates. In addition to fluxes, we observed that for ecYeast-GEM, protein resource usage becomes limiting at a dilution rate of 0.28 h^−1^ (Extended Data Fig. 3), at which only 42% of the protein budget was used by ecaYeast-GEM at the same growth rate. Instead, the switch to fermentation was imposed by limitation on the pool of the mitochondria, where the ratio of enzyme mass between the mitochondria and the cell total fell from 0.58 at 0.025 h^−1^ to 0.35 at 0.28 h^−1^, and to 0.28 at 0.4 h^−1^. For the variant without pool bounds, the model stayed above a 0.5 ratio at every dilution rate. Therefore, ecaYeast-GEM describes the Crabtree effect as a reallocation of enzyme resources away from the mitochondria once the compartment reaches its capacity.

Given that ecaYeast-GEM recapitulates the Crabtree effect when mitochondrial enzyme capacity is limited, we next assessed: (i) how much enzyme the mitochondria can hold when growing on different carbon sources and (ii) how changes to the mitochondrial volume ratio affect growth. To this end, we examined the predicted maximum specific growth rate while applying a scaling factor to the mitochondrial volume ratio. We found that at maximum specific growth rates, the cytosol exhibited the largest share of enzyme mass on all carbon sources, followed by the mitochondria (Figure 3A). Further, we observed decreasing growth rates upon increasing the limit on the mitochondrial volume ratio (Figure 3B).

**Fig. 3.**
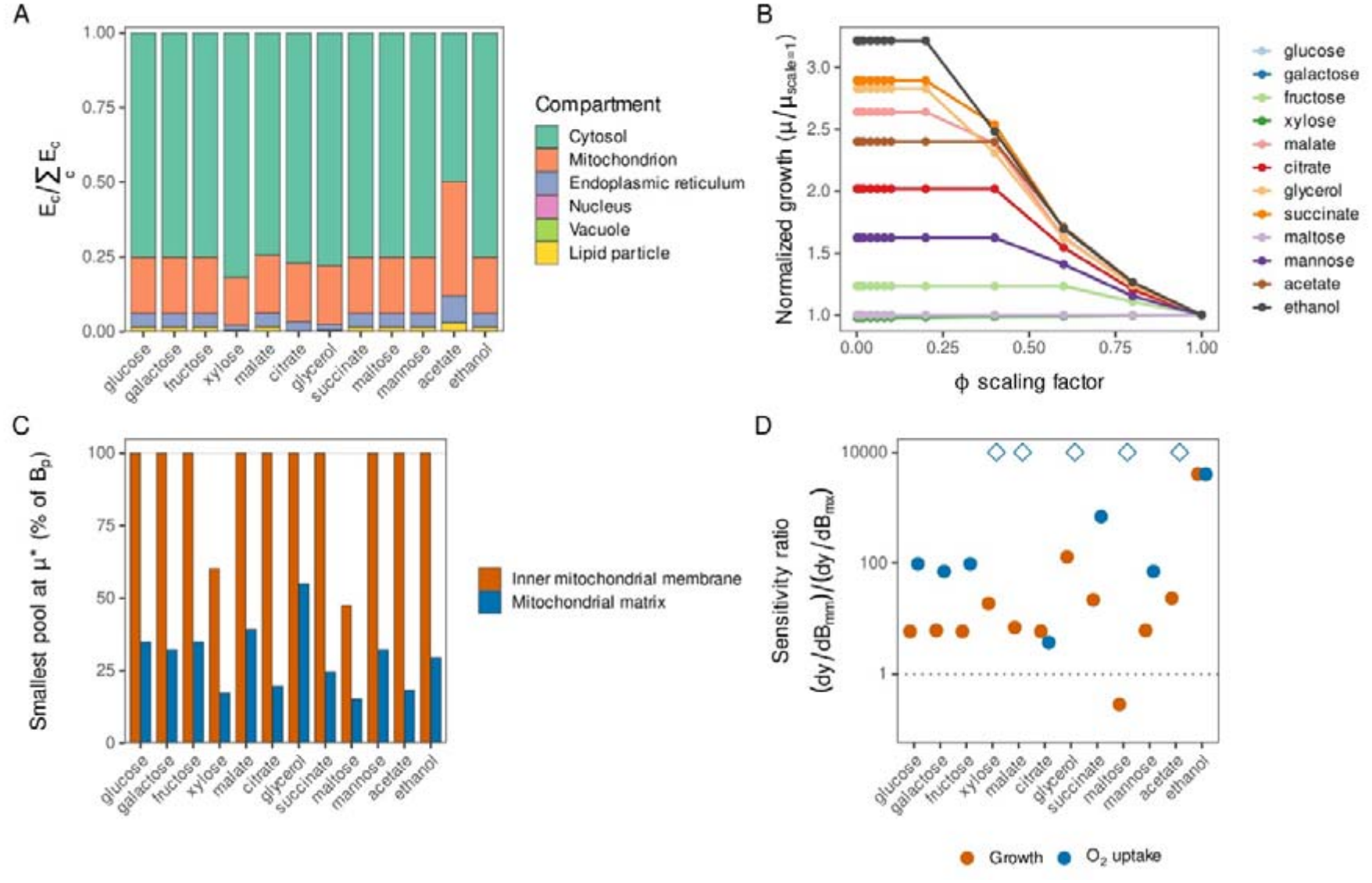
POLECAT enables prediction of compartment-specific responses to enzyme capacity limitation. **A** Share of enzyme mass distributed between compartments for different carbon sources. The share represents the ratio between the enzyme usage of a compartment and the total enzyme pool. **B** Limits on mitochondrial volume ratio and its impact on growth. Normalized growth is calculated by dividing the predicted growth rate at a given scaling factor *α* by the growth rate whsen the scaling factor is 1. **C** The smallest value for the compartment enzyme pool of the mitochondrial matrix and inner mitochondrial membrane that support growth at the maximum growth rate. **D** Sensitivity ratio of growth and O_2_ uptake to variations in the compartment enzyme pool for the mitochondrial matrix and inner mitochondrial membrane.

Next, we expanded this simulation to better assess how protein allocation affects the Crabtree effect, given that in previous simulations, no mitochondrial sub-compartment were considered. To increase the resolution of predictions, we split the mitochondrial compartment into two separate sub-compartments: the mitochondrial matrix and the inner mitochondrial membrane. We simulated growth where parameters (i.e., volume ratios and enzyme bounds) from one mitochondrial sub-compartment were fixed, while varying those of the other sub-compartment (Methods). We observed that the inner mitochondrial membrane always reaches the upper bound at maximum growth, while the matrix varies between 15% and 55% of the upper bound (Figure 3C). For eleven out of twelve carbon sources, reducing the enzyme pool of the inner mitochondrial membrane lowered both growth and oxygen uptake, and growth was 6- to 100-fold more sensitive to this pool than to that of the mitochondrial matrix (Figure 3D). Together, these results show that respiration is limited by enzyme allocation to the inner mitochondrial membrane, a level of resolution that cannot be achieved using pcGEMs without enzyme compartmentalization.

To examine the predictive power of (compartmentalized) protein abundances, we compared the predictions of the different model variants to proteomics measurements for 43 conditions, divided between batch and chemostat cultivation ^17^, which also included data on growth and exchange fluxes (Methods). Using Pearson correlation of log-transformed abundances, the performance based on total enzyme abundance ranged between 0.33 and 0.34 for all models (Figure 4A). Next, we compared predicted compartment pools with measured compartment enzyme mass fractions and similarly observed correlations ranging from 0.33 to 0.36 (Figure 4B). We further checked how the compartment enzyme pool bounds for the calibrated model compare with the data. Without the calibration of bounds, the model overallocated enzyme to the mitochondria (Extended Data Fig. 4). For instance, in the batch culture, the uncalibrated model allocated 226 mg gDW^−1^ of enzyme in comparison to the measured 55 mg gDW^−1^; the calibrated model, on the other hand, resulted in a mitochondrial pool bound of 41.9 mg gDW^−1^, in better agreement with the measured protein mass.

**Fig. 4.**
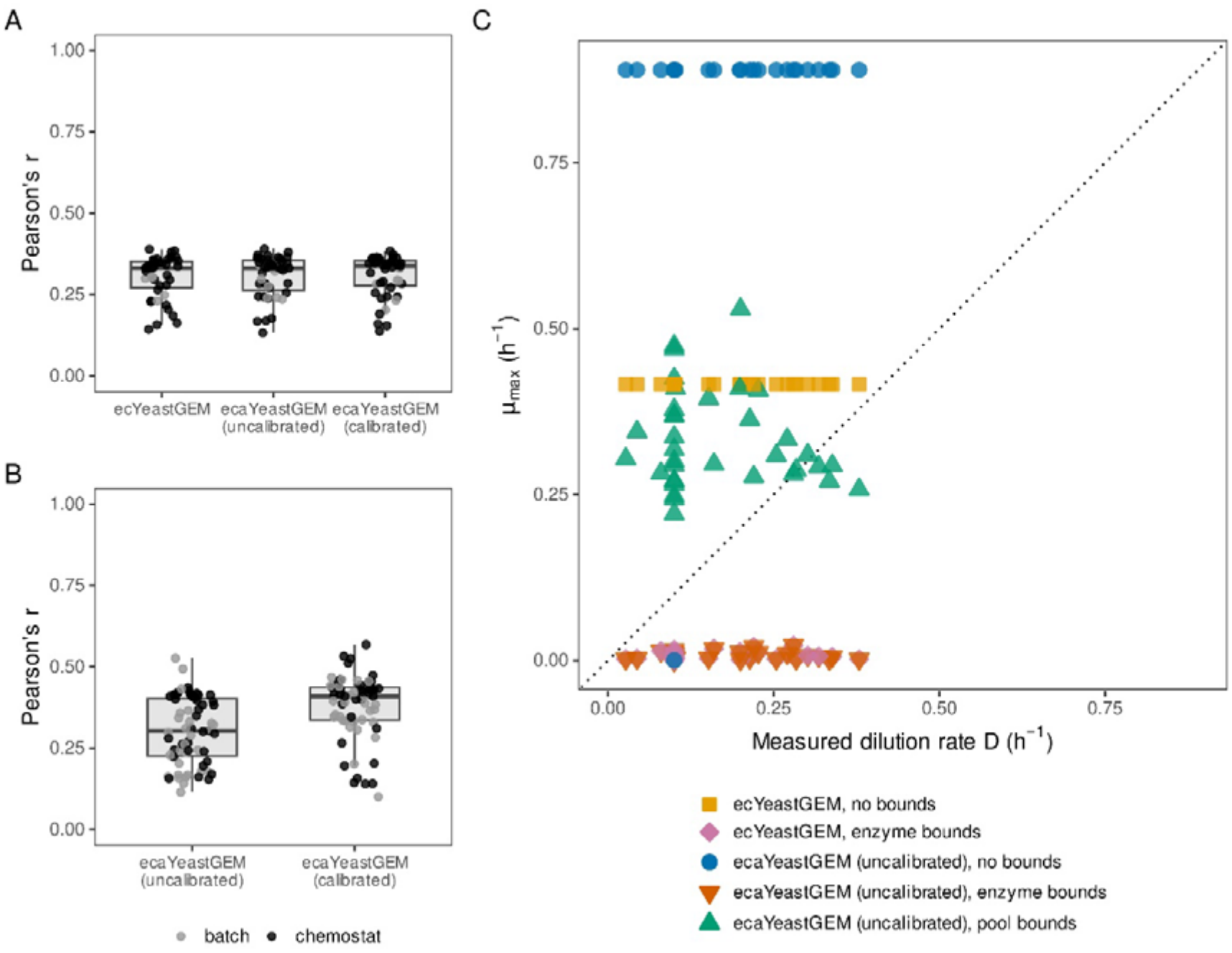
Integration of measured enzyme abundance in POLECAT improves prediction of specific growth rate. **A** Pearson’s correlation between predicted and measured enzyme abundance for individual enzymes, for 43 conditions divided between batch and chemostat growth. **B** Pearson’s correlation between predicted and measured compartment-specific enzyme mass fractions, for 43 conditions divided between batch and chemostat growth. **C** Comparison between predicted specific growth rates for different model variants, with or without integration of proteomics data, and the measured dilution rates.

The availability of measured compartmentalized protein abundances allowed us to examine the quality of growth predictions by the different model variants when these data are integrated as model bounds. Using the data from the same 43 growth conditions ^17^, we found that both ecYeast-GEM and ecaYeast-GEM predicted growth rates of at most 0.023 h^−1^, a median 25-fold below the measured values (Figure 4C). When using the measurements for compartment pools, the predicted growth rate reached the experimental dilution rate in 32 of 36 chemostats, failing only at the four highest rates (D ≥ 0.32 h^−1^). In two of the seven batch conditions, the mitochondrial pool was also at its bound, and oxygen uptake was limited in proportion to the measured mitochondrial enzyme mass. In these two conditions, the model predicted the production of ethanol, although at a smaller rate than measured (9.8 against 27.0 mmol gDW^−1^ h^−1^, and 2.3 against 16.0 mmol gDW^−1^ h^−1^). In the chemostats, the measured mitochondrial mass did not limit respiration at any dilution rate. For all 43 conditions, the endoplasmic reticulum (ER) pool was at its bound, and the maximum growth rate was proportional to the measured ER enzyme mass (3.8 to 12.2 mg gDW^−1^). Taken together, different model variants are indistinguishable when integrated with proteomics measurements at the individual enzyme level, while integration of proteomics at the compartment enzyme pool level can relate measured organelle protein mass to growth rates supported by the ER, and the respiration supported by the mitochondria.

The simulation of metabolic shifts such as overflow metabolism is the hallmark of pcGEMs. Our findings showed that the Crabtree effect occurs as a redistribution of enzyme resources once the mitochondria reach the limit on their enzyme budget. Similarly, using a constrained allocation FBA (CAFBA) model of *E. coli* ^13^ to account for the plasma membrane as an additional proteome sector, termed membrane-associated CAFBA (MAFBA), Garcia-Benitez *et al*. ^18^ observed that acetate secretion in *E. coli* is achieved when the proteome sector for the plasma membrane, one of the most protein-crowded membranes in the cell ^19^, reached the imposed cap. In contrast to MAFBA, POLECAT represents organelles and sub-compartments explicitly rather than as divisions of the protein pool based on metabolic functions. This permits POLECAT to investigate organelle-specific trade-offs in resource usage, which Garcia-Benitez *et al*. ^18^ identified as a limitation of CAFBA and its derivatives. In addition, using the model of metabolism and expression (ME model) pcYeast under glucose-limited chemostat conditions, Elsemman *et al*. ^20^ predicted that the onset of ethanol formation is caused by a limitation on the mitochondrial membrane space. Therefore, POLECAT with the simpler ecaYeast-GEM model predicts phenotypes that agree with those of a model of much higher complexity and parameterization. The limit on mitochondrial enzyme capacity also explains the trade-off in switching from respiration to fermentation. Previous studies linked this metabolic switch to proteome efficiency ^21,22^. However, models that include a single proteome budget cannot explain this trade-off since, without a resource cap on mitochondria, this metabolic switch depends on *k*_*cat*_ changes of only about 5%, a value that appears independently of proteome efficiency ^23^.

The availability of compartment-specific absolute proteomics ^17^ enabled us to compare and integrate enzyme abundance data into the ecaYeast-GEM using POLECAT. We examined how predicted enzyme abundance in different model variants correlates with the data, then used the enzyme abundance data to constrain individual enzymes or compartment pool bounds in different model variants. At the individual enzyme level, results were indistinguishable between model variants, whereas they were informative at the compartment level. Model variants with bounds at the compartment enzyme pool could predict growth rates in agreement with experimental dilution rates, and the ER pool was limiting growth at higher growth rates. Lu et al. ^17^ also observed this, reporting that the set of enzymes in a compartment follows the growth rate, whereas random sets containing the same number of enzymes do not.

In summary, we introduced an approach for compartmentalization of enzymes in pcGEMs, POLECAT, that considers constraints on compartment volume and enzyme resource usage to predict compartment-specific phenotypes, neglected by current constraint-based modelling approaches. POLECAT does not consider the complex protein expression machinery of ME models ^24^ or proteome allocation sectors of CAFBA/MAFBA ^13,18^ and requires fewer adjustments to *k*_*cat*_ values than GECKO models. As ecaYeast-GEM is based on ecYeast-GEM, differences in phenotype predictions come from the compartmentalization scheme alone that is performed relying purely on linear constraints. Therefore, the inclusion and bounding of compartment volume ratios and compartment enzyme pools in POLECAT follow observed spatial organization of enzyme resources, providing a generalizable framework to explore organelle-level resource allocation and its impact on metabolism in eukaryotic cells.

## Methods

### Restructuring of pcGEMs to assign enzymes to compartments

To generate a pcGEM that accounts for compartmentalization of enzyme usage, we first used the GECKO Toolbox 3 ^11^ to integrate enzyme parameters into the *Saccharomyces cerevisiae* model Yeast9 ^25^ following the standard reconstruction protocol and using DLKcat as the *k*_*cat*_ predictive tool. We used default parameters, since the standard reconstruction protocol is already tailored to *S. cerevisiae*. We used the COBRA Toolbox 3 ^26^ and the RAVEN Toolbox 2 ^27^ for all model refinements.

Before restructuring the pcGEM, we performed curation on reactions to ensure their enzymes would be set to their correct compartments. Several reactions of the electron transport chain (ETC) were localized in the mitochondrial matrix, since the reactions in the original GEM are erroneously located in this compartment. We reassigned the reactions and their associated metabolites and enzymes to the inner mitochondrial membrane. The list of reactions and metabolites that were reassigned is provided in Supplementary Table 1.

The GECKO3 formulation considers all enzyme pseudo-metabolites and usage pseudo-reactions to be located in the cytosol by default. To compartmentalize the protein pools, we assigned each enzyme to the protein pool of the compartment in which the corresponding reaction takes place. As a result, the allocation of each protein pool must respect the weighted sum of protein mass allocated to different compartments dependent on the ratio between each compartment’s volume and the total cell volume. Together, the full set of constraints is:

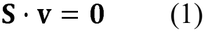

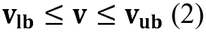

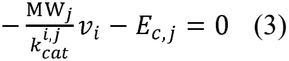

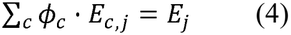

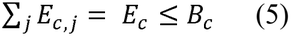

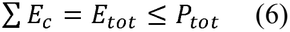

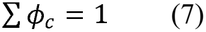

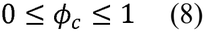

where *S* is the stoichiometric matrix, *v* is the flux distribution, **v**_lb_ is the vector of lower bounds, **v**_ub_ is the vector of upper bounds, MW_*j*_ is the molecular weight of enzyme *j*, 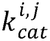 is the turnover number of enzyme *j* that catalyses reaction *i, v*_*i*_ is the flux through reaction *i, E*_*c,j*_ is the enzyme usage for enzyme *j* in compartment *c, E*_*j*_ is the total pool of enzyme *j* across all compartments, *E*_*c*_ is the total pool of enzymes in compartment *c, B*_*c*_ is the upper bound of the enzyme pool of compartment *c*, which can be included to limit the enzyme pool or be left out of the problem, *ϕ*_*c*_ is the volume ratio of compartment *c, E*_*tot*_ is the total enzyme pool allocated to reactions, and *P*_*tot*_ is the total protein in the cell. We name the resulting enzyme compartment allocation model ecaYeast-GEM.

### Parameterization of the ecaYeast-GEM model

We fixed the *ϕ* values of the endoplasmic reticulum, lipid particle, mitochondria, nucleus, and vacuole to experimentally determined values. To this end, we used the organelle volumes (in *μm*^3^) measured by Perktold *et al*. ^28^ and divided them by the total cell volume (*μm*^3^) measured by Chan and Marshall ^29^. Given that the sum of *ϕ* values must be 1 (Eq. (7)), the remaining fraction is set to the cytosol:

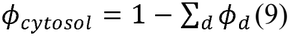

where *d* is any compartment different from the cytosol. The compartments without experimental measures were lumped with the cytosol and share the same *ϕ*_*cytosol*_ value. The volume ratios are shown in Supplementary Table 2.

The compartment volume ratios enter as a cost of the enzyme in the shared compartment pool. This allows smaller compartments to have a larger enzyme density than bigger compartments. This is consistent with experimental evidence that protein density in organelles is not uniform across the cell ^30^. However, the limit on how much enzyme any compartment can physically hold is not represented. This compartment enzyme usage limit, defined as *B*_*c*_, can be set to a specific value to restrict the enzyme pool in the compartment, or be left with the default upper bound value for reactions in the model of 1000, leading to two variants of the model. We determined the enzyme pool of each compartment with a Latin hypercube of 10000 samples on the compartment pools, where each compartment pool upper bound is:

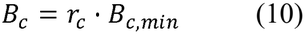

where *r*_*c*_ is the scaling factor ranging from 1 to 10^−3^, and *B*_*c,min*_ is the minimum value for the enzyme pool of compartment *c* at the onset of the Crabtree effect. To determine *B*_*c,min*_ and the onset of the Crabtree effect, each sample was simulated over a range of dilution rates, where we fixed the growth rate to a given dilution rate *D* at which we minimized the substrate uptake rate *v*_*substrate*_:

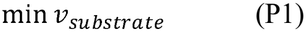

s. t.

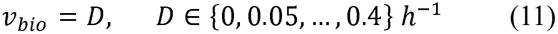

including constraints in Eqs. (1)–(10), where *v*_*bio*_ is the growth rate. For each sample series, we compared the uptake rates of glucose and oxygen and the secretion of CO_2_ and ethanol to ecYeast-GEM. The sample with the lowest deviation from ecYeast-GEM was selected as the calibrated, pool-constrained model. The deviation from ecYeast-GEM is defined as the sum of the root-mean-squared errors (RMSE) of the compared exchange fluxes, plus the relative error of the predicted growth rate.

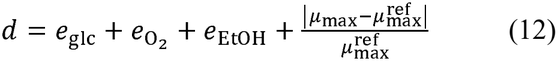

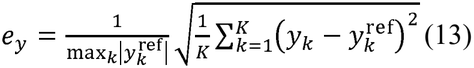

where *d* is the deviation, *e*_*y*_ is the RMSE for exchange reaction *y*, and *k* is the index of dilution rate in *D* (Eq. (11)). This parity between models allows us to investigate whether the inclusion of compartmentalization alone is sufficient to predict phenotypes that a model without enzyme compartmentalization cannot predict.

To further investigate the effects of model parameterization, we generated models with and without *k*_*cat*_ sensitivity tuning. We further tested whether performing *k*_*cat*_ sensitivity tuning before or after the POLECAT restructuring affects the predictions. In all scenarios, we used the default GECKO3 *k*_*cat*_ sensitivity tuning function. These models were employed in all simulations described below unless stated otherwise.

### Benchmarking phenotype predictions and compartment usage

To evaluate the predictive capabilities of ecaYeast-GEM, we simulated growth in batch and chemostat conditions under different carbon sources. For batch growth, we performed conventional flux balance analysis (FBA) to maximize the growth rate:

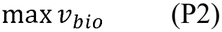

subject to constraints in Eqs. (1)–(9). For the chemostat simulation, we simulated a range of dilution rates fixing the growth rate to each dilution rate, as in P1. For both batch and chemostat simulations, we used glucose, galactose, fructose, xylose, malate, citrate, glycerol, succinate, maltose, mannose, acetate, or ethanol as substrates. These substrates were also used as carbon sources for all further simulations described in this section.

Next, we performed flux variability analysis (FVA) ^31^ to evaluate the range of metabolic fluxes for the compartmentalized model. We performed this analysis for ecaYeast-GEM with and without compartment enzyme pool bounds (*B*_*c*_), for the original ecYeast-GEM, and for the conventional GEM Yeast9. To find the flux ranges, the flux of each reaction was maximized and minimized:

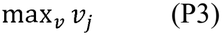

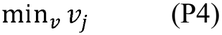

subject to constraints in Eqs. (1)–(9) for ecaYeast-GEM, Eqs. (1)–(3) and (6) for ecYeast-GEM (not considering compartmentation), and Eqs. (1) and (2) for Yeast9. In addition, we performed FVA using a fixed growth rate of 0.1 *h*^−1^ applying Eq. (11) to problems P3 and P4.

To benchmark the new formulation, we checked how the compartmentalized model compares to the original model without compartmentalization regarding fit to experimental chemostat data. We performed the chemostat simulation as before, and for each dilution rate, we minimized the uptake of glucose. Then, we set up and compared two separate problems: first, we minimized total protein usage:

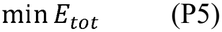

under the constraints in Eqs. (1)–(9). Then, for both the models with and without compartmentalization, we solve a second problem in which we minimize the weighted L1 distance between predicted and measured exchange fluxes of oxygen, carbon dioxide, glucose, ethanol, acetate, pyruvate, and glycerol (from van Hoek et al. ^32^):

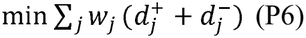

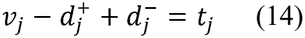

in addition to constraints in Eqs. (1)–(9) for ecaYeast-GEM and Eqs. (1)–(3) and (6) for ecYeast-GEM (not considering compartmentation), where 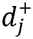 is the positive deviation of the predicted flux from the measured flux, 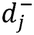 is the negative deviation of the predicted flux from the measured flux, and *t*_*j*_ is the measured flux for reaction *j*, where at optimality:

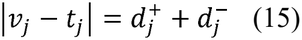

and *w*_*j*_ is the weight of reaction *j*, defined as:

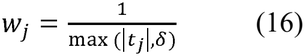

where *δ* is the weight floor, set as 0.01.

### Limitations in protein allocation for the mitochondrial matrix and membrane

The compartmentalized enzyme usage now allows us to investigate how growth responds to limitations in resource allocation to compartments. To assess this effect, we evaluated how changes to the mitochondrial volume ratio affect growth using compartment ratio values subject to a scaling factor:

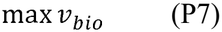

s. t.

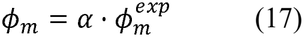

and constraints in Eqs. (1)–(9). Here, *α* is the scaling factor ranging from 1 to 10^−3^, to evaluate the effects of limiting mitochondrial capacity, and 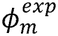 is the volume ratio calculated from experimental data ^28,29^.

For the next simulation, we split the mitochondrial compartment into two separate sub-compartments, the mitochondrial matrix and the inner mitochondrial membrane, to investigate how protein resources are distributed across these two compartments and how growth responds to changes in either compartment. We then performed simulations where parameters from one compartment are varied while the other remains fixed. This allows us to investigate whether respiration is limited by membrane or by matrix activity. Given that only 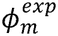 is available, we represent the volume ratio of the mitochondrial matrix, *ϕ*_*mx*_, and the volume ratio of the inner mitochondrial membrane, *ϕ*_*mm*_, as fractions of 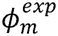, such that:

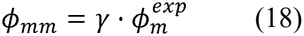

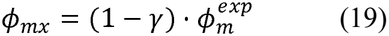

where *γ* is the fraction of the mitochondrial membrane. Given that *γ* is not measured, we repeat all simulations using values of 0.25, 0.5 and 0.75. The upper bound of the entire mitochondrial enzyme compartment pool, *B*_*m*_, is similarly split:

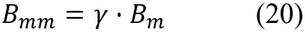

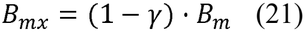

where *B*_*mm*_ and *B*_*mx*_ are the upper bounds for the enzyme compartment pools of the inner mitochondrial membrane and the mitochondrial matrix, respectively. For each carbon source, we predict the maximum growth rate (P2), then minimize the mitochondrial matrix compartment pool at the fixed growth rate:

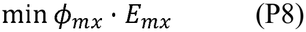

s. t.

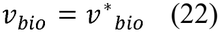

subject to constraints in Eqs. (1)–(9), and including Eqs. (18)–(21), and likewise for the inner mitochondrial membrane:

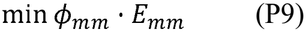

Next, we maximize growth where one pool is fixed, while the other is varied:

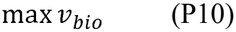

s. t.

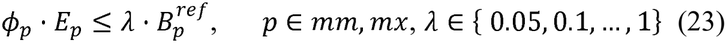

where 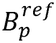 is the reference size of the compressed sub-pool, predicted in Problems P8 and P9, subject to constraints in Eqs. (1)–(9) and (18)–(21). We then calculate a sensitivity measure for each compartment:

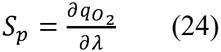

where 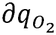 is the variation in oxygen uptake flux, and *∂λ* is the variation in the scaling factor. Since *λ* increases as relaxation increases, a positive *S*_*p*_ means that relaxing the volume ratio for that compartment raises respiration, while a negative *S*_*p*_ decreases respiration.

### Integration of absolute proteomics data

We integrated the compartment-aware absolute proteomics data from Lu et al. ^17^ into ecaYeast-GEM to further evaluate its predictive capabilities. First, we were interested in how the predictions of enzyme usage correlate with the proteomics measurements. We simulated growth in batch conditions (P2) and a chemostat over increasing dilution rates (P1). Then, we calculated the Pearson correlation in log10-space between the usage of each protein (*E*_*c,j*_) from the simulation and the measured mass fraction (in *mg* · *g*_*DW*_^−1^) in the proteomics data. Since the proteomics data provide mass fractions for an entire compartment, we also checked the correlations between enzyme compartment pools (*E*_*c*_) and compartment protein mass fractions. We used the average value between replicates for all conditions, and only used data from compartments that match the compartments present in the model.

Next, we applied the compartment protein mass fractions as the upper bound for compartment pools. We simulated batch growth (P2) and a chemostat (P1) in the same conditions as before but replacing the *B*_*c*_ in Eq. (5) with:

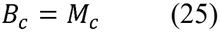

where *M*_*c*_ is the measured enzyme mass fraction for compartment *c*. In a separate simulation, we employed the original GECKO3 approach, where each protein is individually constrained:

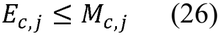

as well as constraining the non-compartmentalized ecYeast-GEM. In all scenarios, we applied the protein mass fractions of all conditions present in the proteomics data that also provided data on growth rates. For the chemostat, we checked the fluxes of glucose and oxygen uptake, and CO_2_ and ethanol production, and compared these to measured exchange fluxes for all conditions that had these measurements available.

## Acknowledgements

M.A.M.F. acknowledges the ALFAFUELS project funded by the European Union under Grant Agreement Number 191122224 (to Z.N.). P.W. and Z.N. acknowledge the financial support by the Deutsche Forschungsgemeinschaft (DFG, German Research Foundation)-SFB 1644/1 – project no. 512328399. Y. H. acknowledges the financial support by the REGUMET project funded by the NovoNordisk Foundation under Project Number 23OC0085412 (to Z. N.).

## Data availability

The code for POLECAT is publicly available in a GitHub repository along with the data for reproducing this work: https://github.com/mauricioamf/POLECAT.

## Extended data

**Extended Data Fig. 1.**
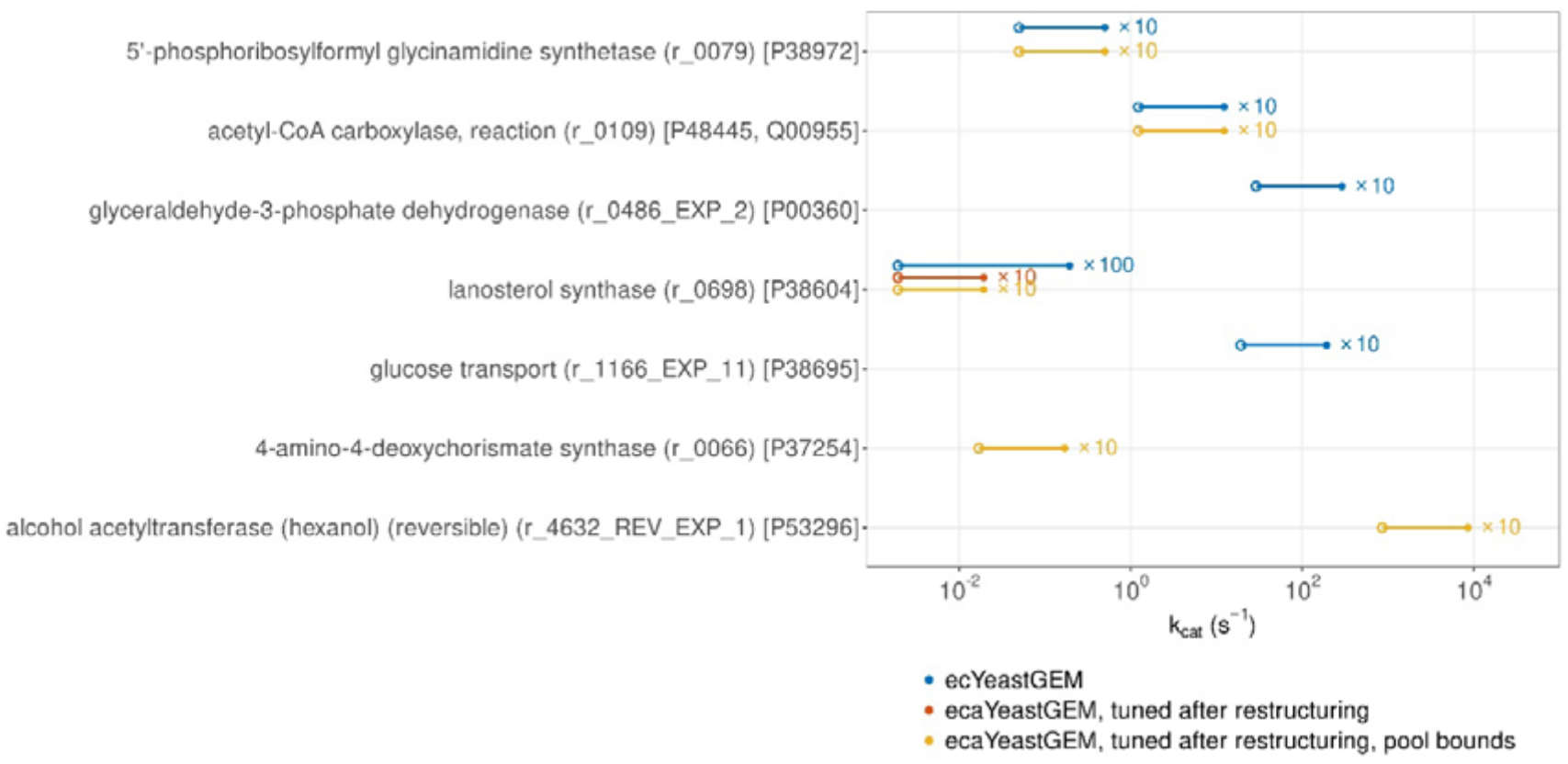
Sensitivity tuning of *k*_*cat*_ values. Rows correspond to reactions in the model where enzymes had their *k*_*cat*_ values tuned to achieve the required growth rate. Sensitivity tuning of *k*_*cat*_ values is performed by first identifying enzymes that limit growth, then iteratively increasing the *k*_*cat*_ values of these enzymes until the desired growth rate is achieved.

**Extended Data Fig. 2.**
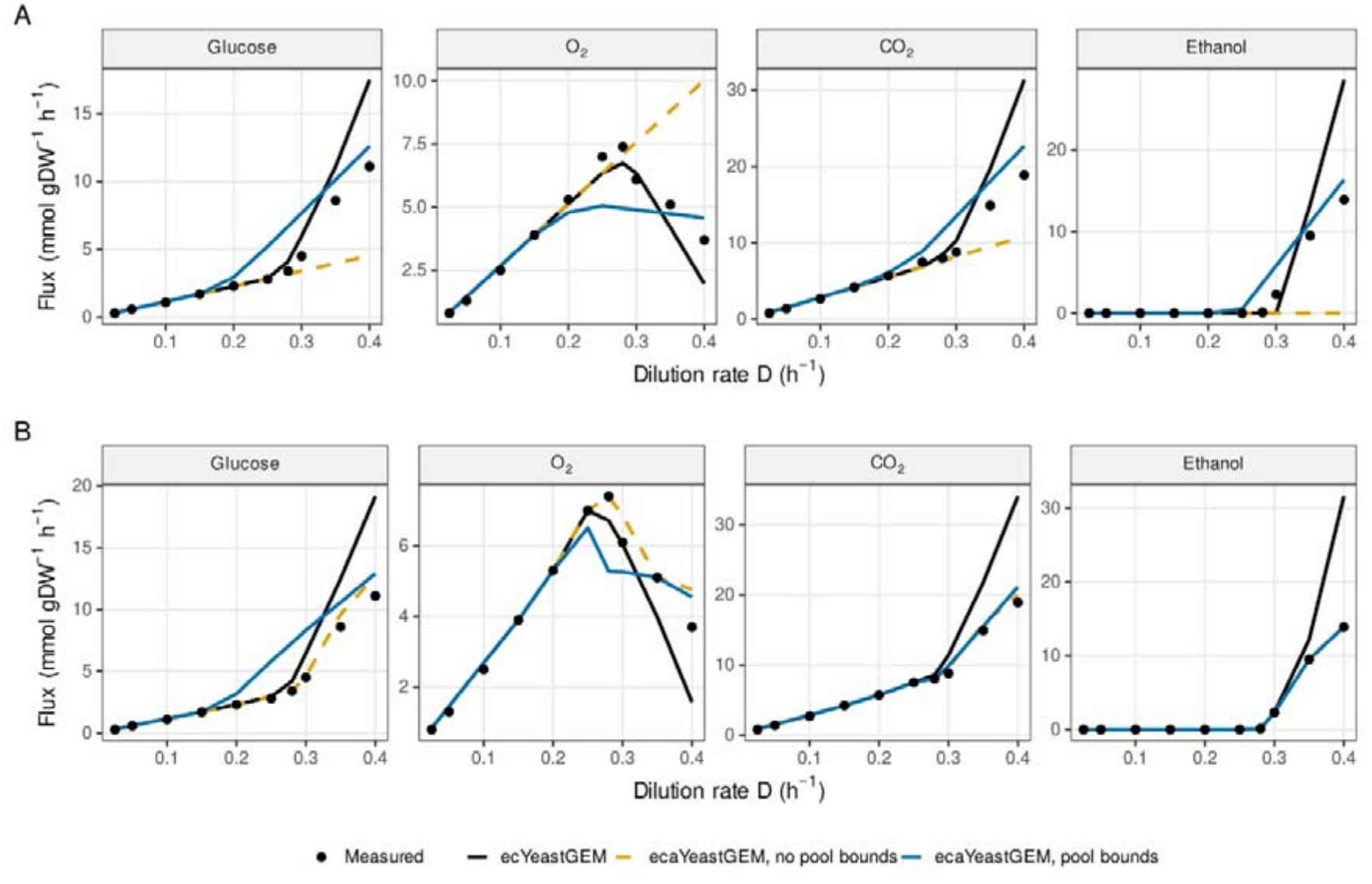
Comparison of predicted exchange fluxes to experimental chemostat data. Comparisons were performed with the measurements of van Hoek et al. ^32^. Exchange fluxes of glucose and O_2_ correspond to uptake, and CO_2_ and ethanol correspond to production. **A** Results from minimizing enzyme usage (see Methods). **B** Results from the weighted L1 distance minimization between predicted and measured exchange fluxes (see Methods).

**Extended Data Fig. 3.**
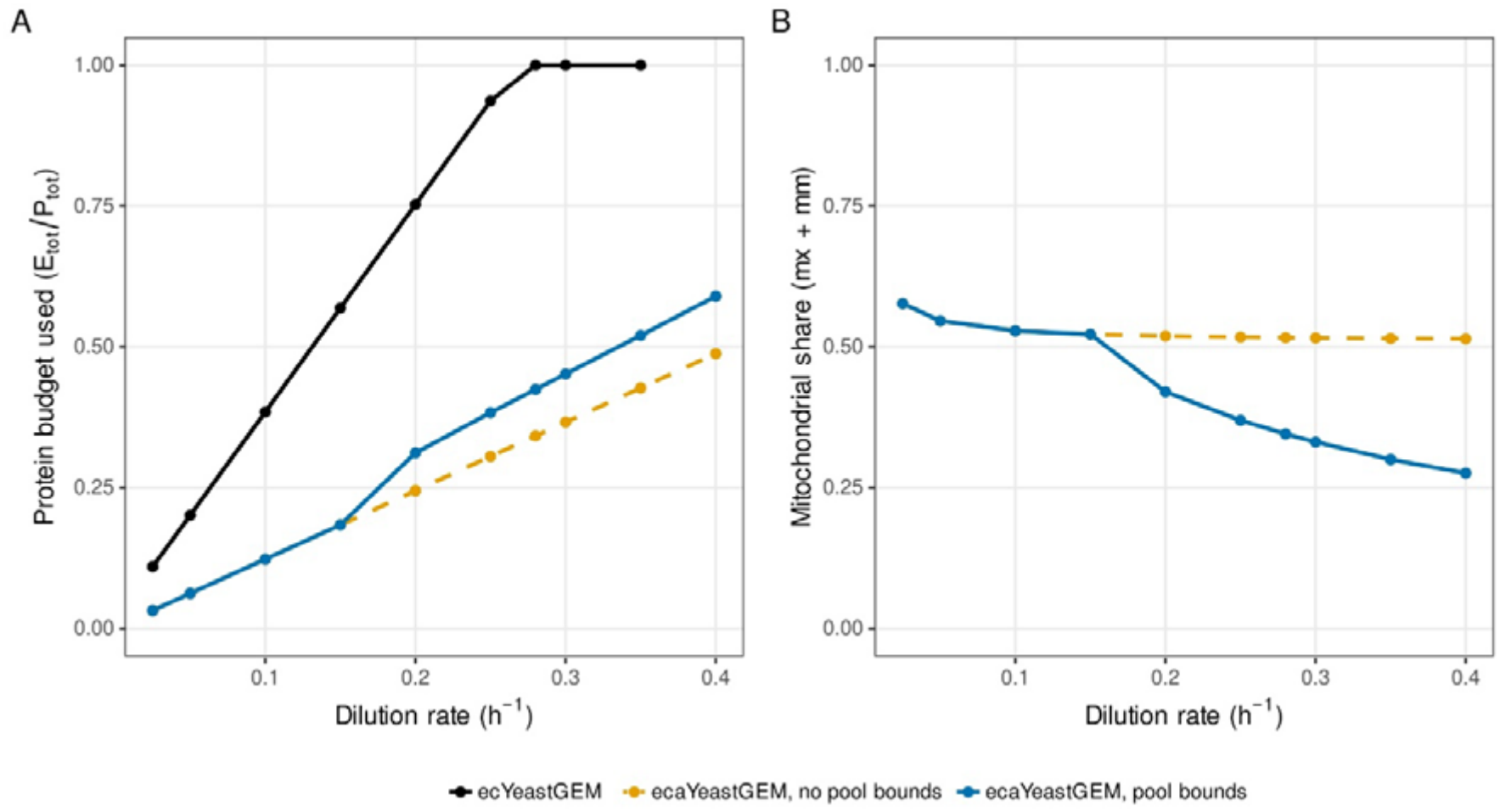
Predicted protein resource usage in glucose-limited chemostats. **A** Fraction of the predicted protein budget used as a function of dilution rate for different model variants. **B** Share of predicted enzyme mass used in the mitochondria for ecaYeast-GEM with and without compartment pool bounds.

**Extended Data Fig. 4.**
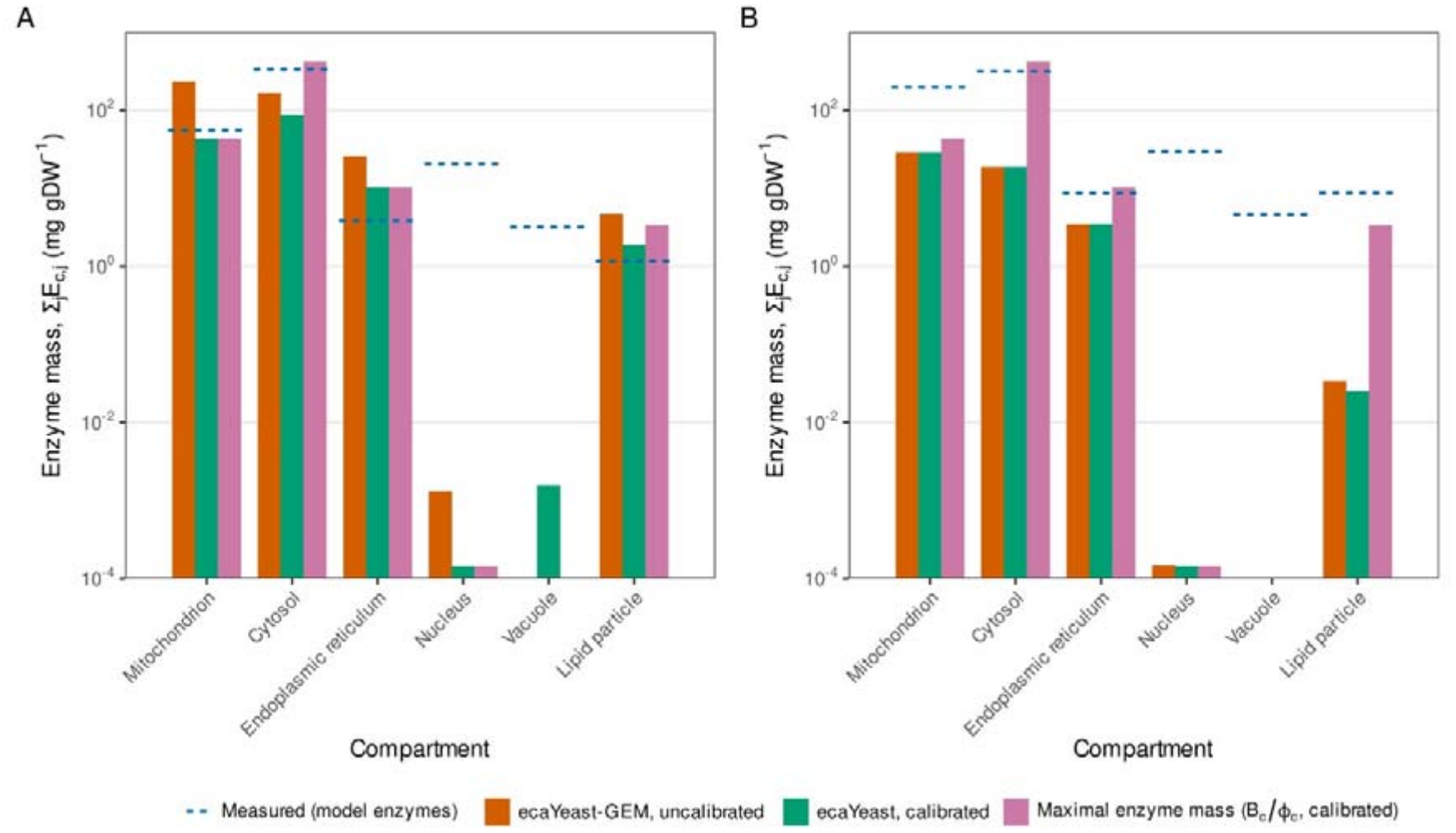
Predicted enzyme mass per compartment compared to measured mass. Predicted enzyme mass corresponds to compartment-specific enzyme usage. **A** Batch culture on glucose. **B** Glucose-limited chemostat at a dilution rate of 0.1 h^−1^.

## Supplementary information

**Supplementary Table 1.** List of reactions and metabolites that were reassigned to the inner mitochondrial membrane.

**Supplementary Table 2.** Compartment volume ratios.

